# Eye movements explain most of the locomotor modulation of mouse visual cortex

**DOI:** 10.64898/2026.12.13.773610

**Authors:** Zaki Alaoui, Joshua B. Melander, David D. Au, Javier C. Weddington, Qing Xu, Youssef Faragalla, Stephen A. Baccus

## Abstract

Mice lack a fovea, yet they make frequent saccades and fixational drift whose visual function is unknown^1,2^. Locomotion strongly modulates responses in mouse primary visual cortex (V1), an effect widely attributed to top-down state signals^3–5^. Here we show that most of this modulation can be accounted for instead by eye movements. We recorded V1 single neuron activity with Neuropixels probes while tracking gaze position and running speed in mice in virtual reality while viewing natural scenes. Encoding models given the gaze-corrected stimulus predicted responses far better than models given the screen image, and for some neurons exceeded the conventional noise ceiling. Locomotion drove saccades and fixational drift through a precise dynamical relationship that led running by about 300 ms, and each saccade elevated drift for several seconds. Saccades and drift in turn transiently elevated V1 activity and stimulus sensitivity by both visual and non-visual effects, and a model driven by eye movements alone, with no locomotion input, captured this increase in both still and running states. Once gaze is measured, running speed on its own accounts for less trial-to-trial firing variance than gaze does, and two thirds of the variance that a conventional analysis attributes to locomotion is instead carried by gaze. We propose that a key function of mouse eye movements is to increase visual sampling of the environment, an effect that increases during locomotion in anticipation of a rapidly changing visual scene.

## Introduction

Vision is an active process in which animals move their eyes to gather information. In primates, eye movements are integral to the study of visual coding^6,7^, with saccades directing the fovea toward objects of interest and fixational drift encoding fine spatial detail in the temporal structure of retinal signals^8,9^. Mice lack a fovea, yet they too make saccades and exhibit fixational drift^1,2^. Saccades evoke strong responses in mouse V1, combining visual responses to image motion with a non-visual signal from the pulvinar^10^, but whether eye movements change the visual neural code to benefit animals without a fovea is unclear.

Answering this question requires knowing the image on the retina, because the visual effect of an eye movement depends on how it moves the scene across each neuron’s receptive field. In mice, encoding models are usually fit to the stimulus in screen coordinates, or use gaze corrections that are learned jointly with the model rather than measured independently^11–13^. Effects of eye movements on V1 responses may therefore be attributed to noise, or to other variables that covary with eye movements. The most prominent such variable is locomotion, which increases V1 responses multiplicatively^3^, an effect commonly attributed to top-down and neuromodulatory signals^4,5^. Yet locomotion also changes the statistics of the retinal input in humans and mice, through self-motion that increases optic flow and through accompanying eye and head movements^13,14^. Studies in primate visual cortex have demonstrated that feature-selective responses follow eye movements during natural vision, and recent cross-species work has found that locomotion modulation of V1 is substantially weaker in marmosets than in mice^15^. What eye movements contribute to vision in the mouse, and how much of the locomotion-dependent modulation of V1 they account for, is not known.

Convolutional neural network models trained on retinal^16,17^ and cortical^11,18^ responses to natural scenes have proven particularly effective at capturing nonlinear response properties, and their interpretability has made them a powerful tool for understanding the computational principles underlying early visual processing. We trained convolutional neural network encoding models on cortical activity using the gaze-shifted retinal image as input, and combined this with analyses of receptive field structure, noise correlations, and stimulus sensitivity to ask how much of what has been attributed to locomotion or cortical noise instead reflects the retinal consequences of gaze shifts. Building accurate encoding models of the visual cortex requires knowing the retinal image rather than what appeared on the screen. Here, by measuring gaze position while recording V1 in head-fixed running mice, we show that locomotion drives eye movements through precise dynamics, that eye movements transiently raise V1 stimulus sensitivity, and that they account for most locomotion-related variance in V1 firing.

## Results

### Gaze correction improves V1 prediction and accounts for noise covariance

We recorded from V1 with Neuropixels probes^19^ in head-fixed mice running in a virtual-reality environment, while presenting natural movies filmed and presented with a mouse-centric point-of-view as well as white noise (Fig. 1A). Eye position was tracked at 30 Hz using an infrared videography system calibrated against fiducial LEDs and accurate to less than one degree of visual angle^20^. Mice made frequent saccades whose peak speed increased with amplitude along a main sequence similar to that of humans^21^ (Fig. 1B, left). Between saccades the eye drifted continuously, with mean squared displacement growing as a power law of time lag (Fig. 1B, right), indicating a random-walk diffusion process. Drift was about six times larger in visual angle than in humans^22^. Because the mouse eye is about nine times smaller, however, the image crossed a similar number of photoreceptors in the two species: about six rod spacings per 100 ms in the mouse, compared with about five human foveal cone spacings.

**Figure 1.**
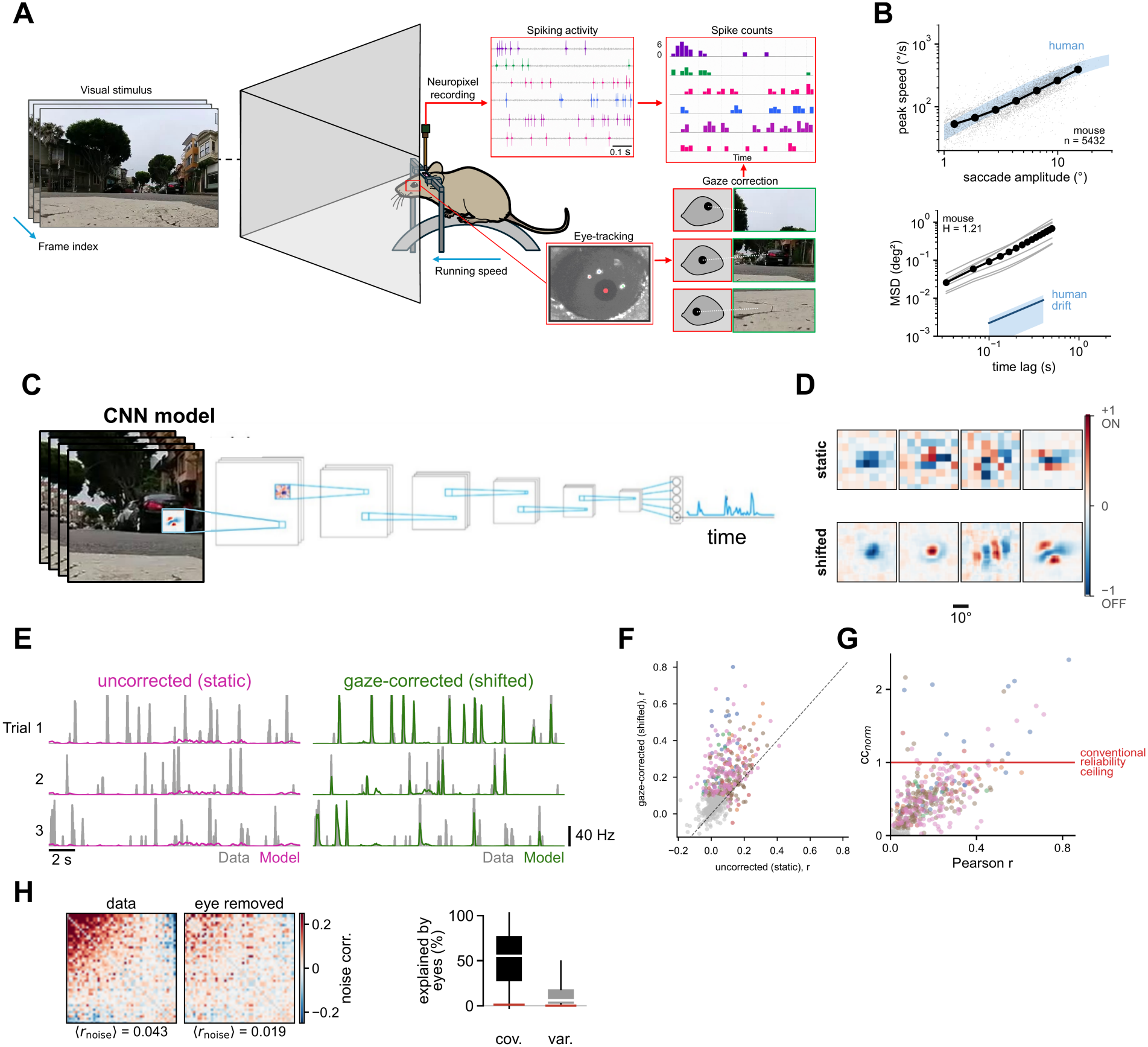
Accounting for gaze improves prediction of responses in mouse V1. **A**, Neuropixels recording in head-fixed mice in virtual reality with eye tracking. **B**, Left, saccade main sequence (peak speed versus amplitude) for mice (n = 6 mice, 5,432 saccades) compared with human values from ref.^21^. Right, mean squared displacement of drift in mice as a function of time lag, showing diffusive statistics compared to human values from ref.^22^. **C**, CNN used to predict single-neuron responses from the stimulus (five layers, 16 channels per layer). **D**, Spatial receptive fields of example neurons estimated from the stimulus in screen coordinates (uncorrected) and from the stimulus shifted by the measured gaze position on each frame (gaze-corrected). **E**, Example responses on repeated trials with predictions of models trained on uncorrected and gaze-corrected stimuli. Because eye movements differ on every trial, the retinal input is never repeated, even when the screen stimulus is. **F,** Prediction accuracy of uncorrected versus gaze-corrected CNNs. All predictions are on held-out data (536 neurons, 7 mice). **G,** Prediction accuracy versus trial-to-trial response reliability. Red line, conventional noise ceiling. Because the gaze-corrected model receives the retinal image on each trial, its accuracy is not bounded by trial-to-trial reliability. **H,** Left, correlation matrix of data and with eye movement contribution removed. Rows and columns are sorted by similarity with the first principal component of activity. Right, covariance and variance (%) contributed by eye movements for two mice.

To test whether these movements influence V1 responses to natural scenes, we presented stimuli created from mouse-centric movies captured with a 360-degree camera mounted at ground level in natural outdoor environments, along with white noise. We fit a convolutional neural network (CNN; five layers, 16 channels per layer) to predict each neuron’s firing from the stimulus (Fig. 1C). First examining white noise responses, we found that receptive fields estimated from the gaze-corrected stimulus using spike triggered averaging showed finer spatial structure than those estimated from the screen stimulus (Fig. 1D, Supp. Fig. 1). We then compared a model of natural scene responses given the stimulus in screen coordinates with one given the stimulus shifted on each frame by the measured gaze position. To evaluate model performance, we presented ten repeated trials of the same clip, allowing us to estimate a noise ceiling from the trial-to-trial variability in neural responses. Because eye position differed on every trial, the retinal input was never repeated, even when the screen stimulus was. The uncorrected model necessarily made the same prediction on every repeat, whereas the gaze-corrected model captured differences in response across trials (Fig. 1E). On held-out data for cells predicted with an r > 0.1 for either model (309 out of 536 cells), gaze correction improved prediction accuracy for 90% of neurons, increasing explained variance by a factor of 4.2 (95% CI 3.6–5.0; Fig. 1F). For some neurons, accuracy exceeded the conventional noise ceiling computed from trial-to-trial reliability (Fig. 1G), indicating that evaluating models against this ceiling overestimates their accuracy. We then computed how much of noise correlations could be explained by eye movements by using the gaze-corrected model of V1 responses to predict each neuron’s response on every repeated trial. Across four mice, eye movements accounted for an average of 46% (range 32–55%) of the mean noise correlation and 54% (41–69%) of the noise covariance. By contrast, they accounted for only 11% (10–15%) of single-cell variance (Fig 1H). Eye positions randomized by shuffling with respect to responses accounted for 1%, 2%, and 1%, respectively. Covariation of activity across repeats therefore reflected, in part, differences in input from eye movements rather than noise.

### Locomotion drives saccades and drift

We next asked how eye movements relate to locomotion. A single model, fit to all data without identifying running transitions, was used to predict saccade rate and drift speed from running speed alone (Fig. 2A,B). Its input was a locomotor command equal to the running speed advanced by 0.32 s, to account for the observation that changes in eye movements preceded changes in running. The command passed through a logarithmic function and then through two parallel kinetic pathways of a structure that could be implemented by single synapses^23^, each followed by a threshold. The saccade pathway responded transiently to a step in the command, and the drift pathway responded in a sustained manner.

**Figure 2.**
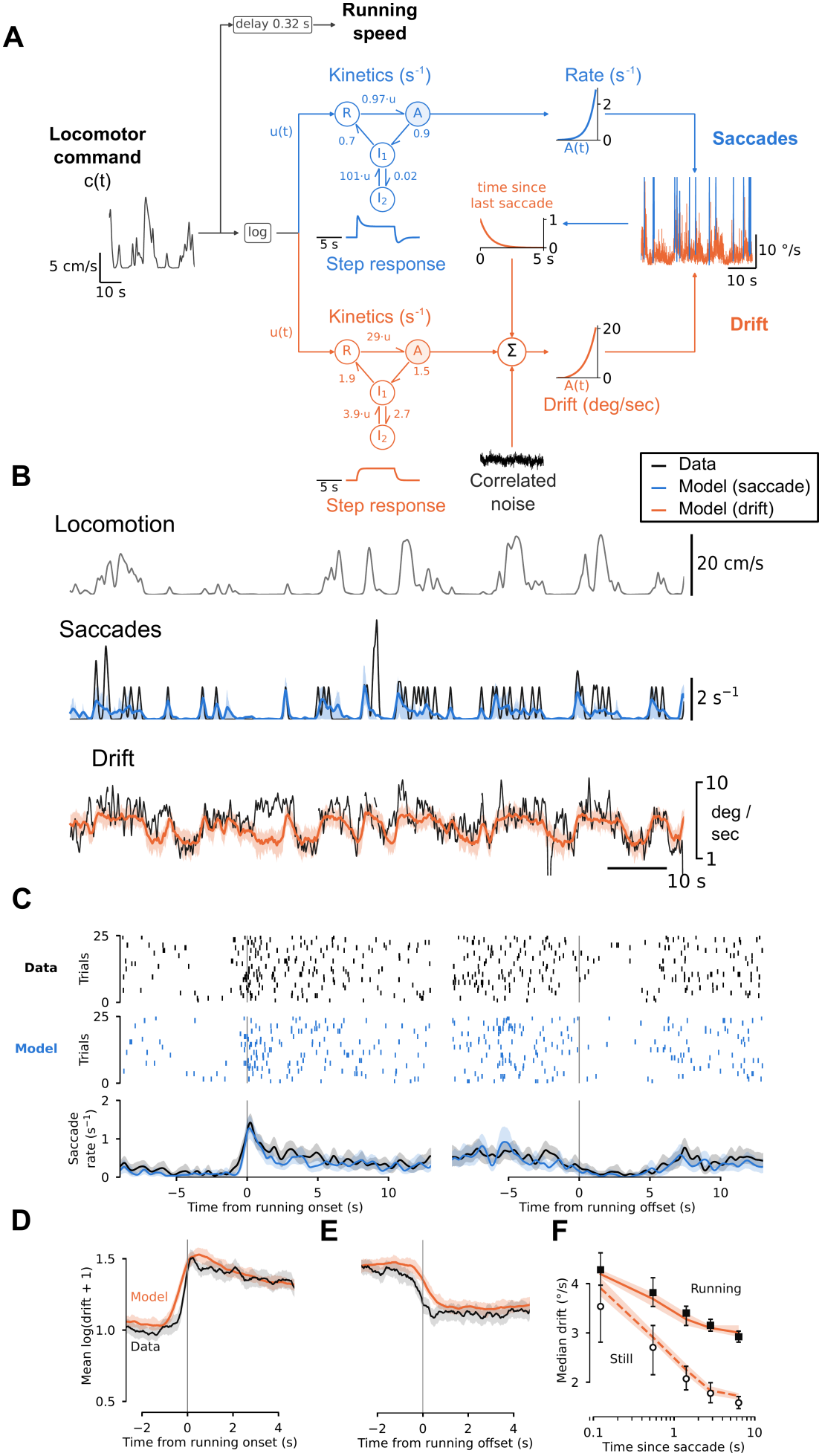
Locomotor state predicts eye movements. **A**, Model predicting saccades and fixational drift from a locomotor command equal to the running speed shifted 0.32 s earlier, fit to all data without identifying running transitions. The command passes through a logarithmic function and then through parallel synaptic kinetics, each followed by a threshold. A saccade-dependent history filter feeds back to drift. Step responses of the kinetic blocks show differentiation in the saccade pathway and integration in the drift pathway. **B,** Locomotion, saccades (model blue, data black) and drift (model orange, data black) with model predictions; shading, 95 % confidence intervals. **C,** Saccade rasters (model blue, data black) and saccade rate (s^-1^) aligned to running onset (left) and offset (right). **D,E,** Drift speed (black) aligned to running onset (**D**) and offset (**E**), with model predictions (orange). **F,** Drift speed as a function of time since a saccade during running (dark squares) and stillness (open circles), decaying over several seconds. Shaded regions are computed with 95% trial bootstrap for data and 2.5–97.5% over 20 simulated runs for the model.

The model reproduced the changes in eye movements at running transitions and across all conditions of locomotion. Saccade rate rose about fivefold at running onset, from 0.3 to 1.5 s^−1^, remained elevated during running and fell at running offset (Fig. 2C). Drift speed nearly doubled at running onset and decreased at offset (Fig. 2D,E). Saccades and drift were also coupled to each other. Drift was elevated immediately after each saccade and decayed over several seconds, both during running and during stillness (Fig. 2F), an effect that the model captured through a saccade-dependent history term. In a window of 3 s, the model predicted the saccade rate with a median of r = 0.5 (0.18 - 0.56, six mice) and drift speed with r = 0.66 (0.49 - 0.80). Thus, saccades and drift were a dynamic function of the locomotor command, with saccades in turn dynamically affecting drift.

### Eye movements raise visual sensitivity

Saccades were followed by a transient increase in V1 firing that peaked about 100 ms after the saccade (Fig. 3A, left). To determine whether this reflected a change in stimulus sensitivity, we fit linear–nonlinear (LN) models to neurons with white-noise receptive fields and compared the nonlinearity before a saccade with that at the post-saccadic peak. The nonlinearity steepened after saccades (Fig. 3A, right), and across neurons the change in slope correlated with the change in firing rate (ρ = 0.56, *n* = 46; Fig. 3B, left). A CNN given only the gaze-shifted stimulus, with no extraretinal input, showed a corresponding change in sensitivity on held-out movies (ρ = 0.46, *n* = 356; Fig. 3B, right); therefore, the change depended on the image. With natural movies, both firing rate and sensitivity increased after saccades, whereas with full-field stimuli firing rate increased but sensitivity did not (Fig. 3C). Thus, sensitivity changes depended on the spatial structure of the visual stimulus.

**Figure 3.**
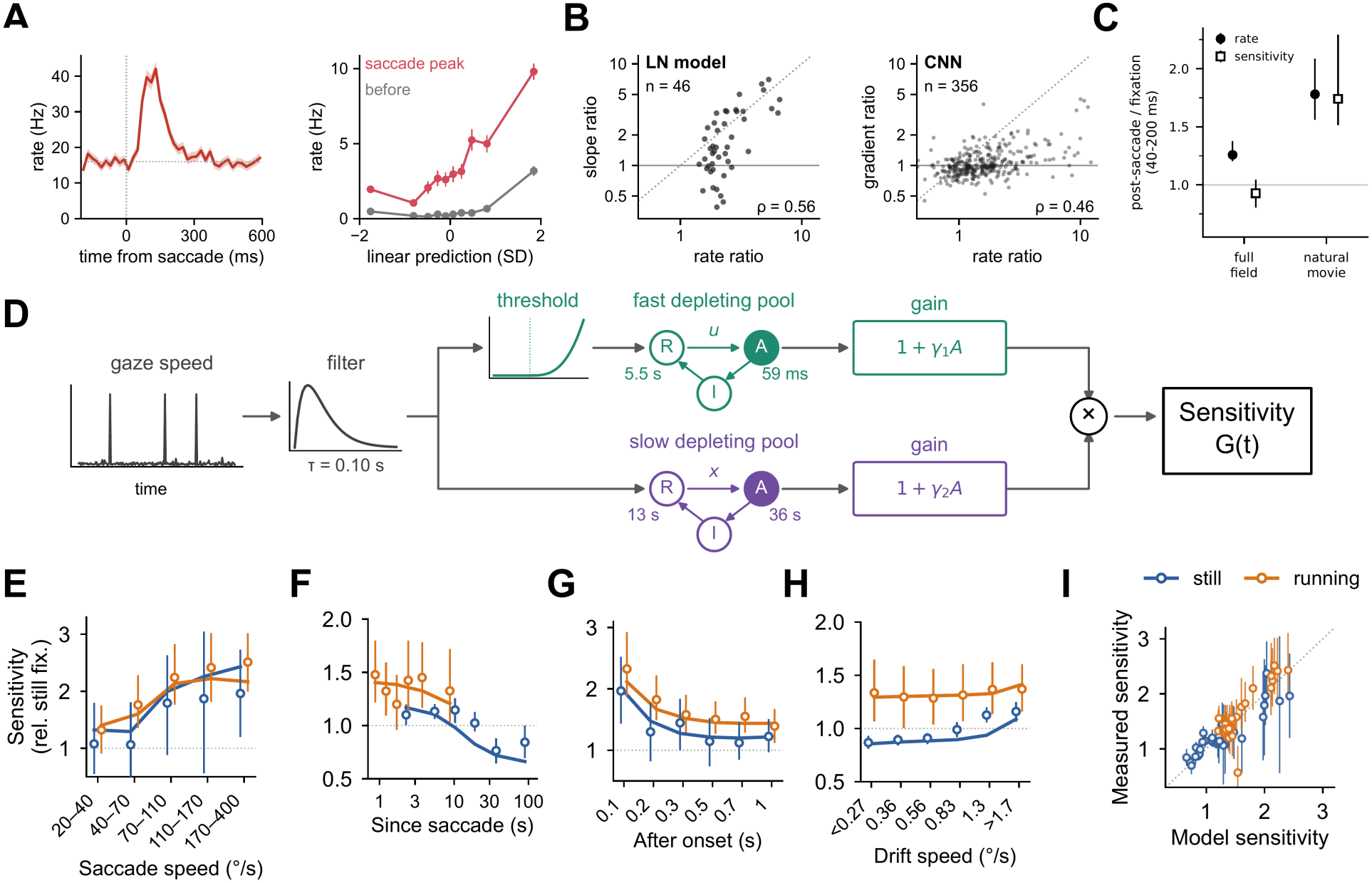
Eye movements transiently raise V1 stimulus sensitivity, independent of locomotion. **A**, Left, mean population firing rate aligned to saccades. Right, LN-model nonlinearity of an example V1 neuron before a saccade (grey) and at the post-saccadic peak (red); mean ± s.e.m. **B**, Left, change in LN sensitivity (slope ratio, peak/before) versus change in firing rate for neurons with white-noise receptive fields (*n* = 46; ρ = 0.56). Right, sensitivity change for a stimulus-only CNN with no gaze input (input-gradient norm, held-out movies; *n* = 356; ρ = 0.46). **C**, Post-saccadic change in activity and sensitivity during full-field and natural-scene stimuli (two mice). **D,** Model. Filtered gaze speed (τ = 0.10 s) drives a thresholded, fast-depleting pathway representing synaptic depression triggered by saccades (59 ms inactivation, 5.5 s recovery) and a slowly accumulating pathway driven by drift (36 s, 13 s), whose gains multiply to give the sensitivity gain *G*(*t*). The model has no locomotion input, and one set of 11 parameters is fit to all data. **E–H,** Sensitivity relative to still fixation as a function of saccade speed (**E**), time since saccade (**F**), time after onset (**G**) and drift speed (**H**), during stillness (blue) and running (orange). Circles, data ± 95% bootstrap confidence intervals (5 mice); lines, model. **I,** Model versus measured sensitivity over all 62 bins of six sensitivity curves that describe the relationship between sensitivity and saccade speed, saccade timing (interval before, time after and time since a saccade) and drift speed (all fixations and long fixations), each measured during stillness and running (see Methods) (*r* = 0.88).

We then asked whether gaze alone could account for the time course of sensitivity. In the model (Fig. 3D), filtered gaze speed (τ = 0.10 s) drove two pathways whose gains multiplied: a thresholded, fast-depleting pathway triggered by saccades (59 ms inactivation, 5.5 s recovery) and a slowly accumulating pathway driven by drift (36 s inactivation, 13 s recovery). The model was fit to capture sensitivity as a function of saccade speed, saccade timing (interval before, time after and time since a saccade) and drift speed (all fixations and long fixations). The model had no locomotion input, and a single set of parameters was fit to both behavioral states. Sensitivity increased with saccade speed (Fig. 3E), was highest immediately after saccade onset (Fig. 3G) and declined with time since the last saccade (Fig. 3F). Sensitivity was higher during running than during stillness, even at matched drift speed (Fig. 3H), which the model attributed to the slow accumulation of preceding gaze motion. Across all conditions of saccades and drift, the model accounted for the measured sensitivity (*r* = 0.88; Fig. 3I).

### Gaze explains locomotion modulation

As previously reported^3^, locomotion increased firing across the population (Fig. 4A), increasing the mean rate by a factor of 1.48 (IQR 1.08 to 1.75). However, locomotion also increases the rate of saccades and the speed of drift (Fig. 2), so its effect on firing could be direct, mediated by eye movements, or both. In the 1–10 Hz band, firing was correlated with both saccades and drift but not with locomotion, and an image-only CNN predicted these correlations (Fig. 4B). At this timescale locomotion predicted less than 1% of the variance of saccade rate or drift speed, so the fast effects of saccades and drift on firing could be separated from the locomotion signal.

**Figure 4.**
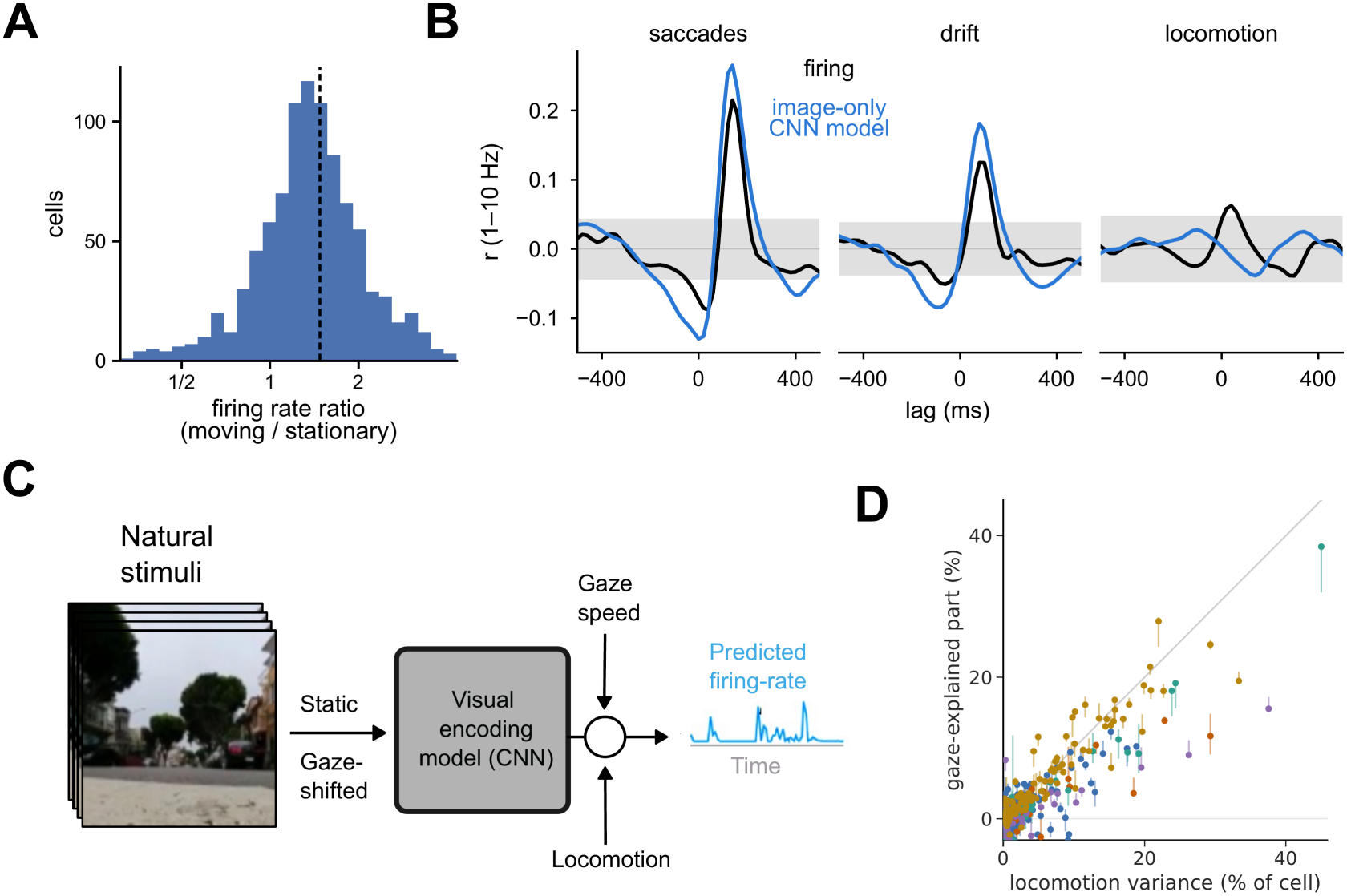
Locomotion-related modulation of V1 responses is largely explained by eye movements. **A**, Modulation of firing by locomotion across a population of neurons. Per neuron, the ratio of mean firing rate while running (wheel speed ≥ 1 cm/s) to that while stationary, over whole sessions, on a logarithmic axis. Dashed line, population average. **B,** Correlation of firing with saccade onsets, drift speed and running speed after band-pass filtering at 1–10 Hz during running, with the prediction of a stimulus-only CNN; grey band, mismatched-series null (mean over five mice). **C,** Schematic of the full model. Its inputs are the visual stimulus (uncorrected or gaze-corrected), the measured gaze trace, and locomotion. **D,** Each point is one cell (431 cells from five mice, one color per mouse). Horizontal axis: the fraction of the cell’s trial-to-trial variance on held-out movie repeats explained by a model with the visual input and running speed only, the conventional locomotion attribution. Vertical axis: the part of that variance also explained by a model that adds the eye-movement pathway, in the same units, obtained as the commonality term of three separately fitted models (visual plus eye movements, visual plus running speed, and all three). The dot is the unpenalized fit; the vertical line spans the values obtained when either the eye-movement or the running-speed pathway was penalized as strongly as the held-out data permitted (see Methods). The diagonal indicates complete explanation by eye movements. Because the vertical coordinate is a difference between refit models, points slightly above the diagonal or below zero are within the single-cell uncertainty of the estimate. Variance is measured in 240-ms bins after removing each series’ trial mean; one cell beyond the axis range is drawn at the edge.

At lower frequencies, eye movements and locomotion could each account for the same firing variance. To separate their contributions, we fit a model with the gaze-shifted stimulus, a readout of the gaze trace and a linear readout of running speed (Fig. 4C), together with the models lacking the gaze inputs, the running-speed input, or both, each fit separately, and scored them on the trial-to-trial variance of held-out repeated trials (431 cells, 5 mice, 240 ms bins). Comparing the fits partitions the variance that running speed explains in each cell into a part that the gaze inputs explain equally well and a part unique to running speed. Across cells, the part that gaze explained rose in proportion to the conventional locomotion credit (Fig. 4D): summed over all cells, gaze accounted for 66% (95% CI 61–72%, bootstrap over held-out trials) of the variance attributed to running speed (32–93% across mice). This fraction did not depend on how the fit divided credit between the two pathways: refitting the model with either the gaze or the running-speed pathway penalized as strongly as the held-out prediction allowed moved it only between 62% and 71%. Visual effects from the image accounted for 42 % (28-71 % across mice) of the effect of gaze (Supp. Fig. 2), with the remainder being a consistent non-visual contribution, possibly from previously reported eye movement motor effects on the cortex^10^. Thus, with gaze measured, running speed on its own accounted for about one third of the variance that a conventional analysis attributes to locomotion, and gaze for the remaining two thirds, in a proportion that ranged from one third to more than nine tenths between mice.

## Discussion

Our results show that in the mouse, as in primates, the retinal image cannot be inferred from the screen. Locomotion drove saccades and drift through precise dynamics that preceded running. These eye movements transiently raised V1 sensitivity, and together they accounted for most locomotion-related variance in V1 firing.

Despite lacking a fovea, saccades followed a human-like main sequence^21^, and drift, although larger in visual angle, moved the image across a similar number of photoreceptors per unit time. Because primate drift whitens natural images and enhances fine detail^8,9,24^, this match suggests that drift is scaled to retinal sampling and that encoding space through time does not require a fovea. In humans, an oculomotor cycle in which each saccade is followed by drift produces a coarse-to-fine sequence: the saccade transient conveys low spatial frequencies, and the steady, whitened input from drift is integrated to build sensitivity to fine detail^25^. We see in the mouse that the oculomotor cycle instead acts on the gain of V1 responses: each saccade transiently increased sensitivity and raised drift speed itself for several seconds (Fig. 2F). Saccades have been proposed to be sized so that each one presents a receptive field with a new image^26^. The post-saccadic increase in sensitivity we observe acts to raise the response to the new image.

Eye movements also change how neural variability should be interpreted. Because retinal input differs across repeats of the same screen stimulus, gaze-corrected models could exceed the conventional noise ceiling^11,12^, and ignoring eye movements overestimated noise correlations by 89% and noise covariance by 132%. Analyses have differed on whether noise correlations limit population coding in mouse visual cortex^27–30^, but none have accounted for eye movements, and these conclusions should be re-evaluated with gaze measured.

Locomotion-dependent gain in V1^3^ has been attributed to neuromodulatory and circuit mechanisms^4,5,31^ and to arousal^32,33^. Our results do not exclude these mechanisms, but indicate that much of the locomotion-related variance reflects changes in visual input caused by eye movements. Although locomotion increases V1 activity in the dark^34^, motor effects of eye movements will persist in darkness, and strong gain control in the cortex is expected to amplify weak input in the absence of visual stimulation^35^, so results obtained without visual stimulation cannot be extrapolated to natural viewing.

The sensitivity increase depended on image structure, which a uniform gain cannot explain, and a CNN without gaze input reproduced it, indicating that visual input can account for much of the effect despite extraretinal saccade signals^10^. Because eye movements changed before running, they likely share a motor command with locomotion^31,36^, and may increase visual sampling in anticipation of the faster-changing input that running produces^14,34^.

These experiments were performed in head-fixed mice, without the head movements that shape retinal input in freely moving animals^2,13,37^. The remaining locomotion-related variance may reflect state signals, visuomotor mismatch^38^ or imperfect gaze measurement, and our gaze-based models include any extraretinal signals locked to eye movements.

Our results indicate that eye movements are a major, and largely unmeasured, determinant of neural coding of visual information in the mouse visual cortex. Accounting for them changes the interpretation of neural sensitivity, variability and behavioral-state modulation, and suggests that the mouse visual system actively increases its sampling of the world when it expects that world to change.

## Methods

### Animals and surgical preparation

All experiments used male C57BL/6J mice (Jackson Laboratory; n = 7), aged 15–25 postnatal weeks. Under isoflurane anesthesia, a custom laser-cut stainless-steel headplate was affixed to the dorsal skull with dental cement (Metabond/OrthoJet). Animals recovered for one week before habituation to the recording rig. Habituation spanned 5–7 days, with daily session duration progressively extended from 30 min to 3 hours while the animal passively viewed visual stimuli under head fixation. Following habituation, a craniotomy was made over right primary visual cortex (V1) under isoflurane anesthesia, and the exposed dura was sealed with 1% low-melt agarose. A gold ground pin was implanted contralaterally. Animals recovered for 24 hours before recording began. All procedures were approved by the institutional animal care and use committee.

### Neural recording and V1 localization

Mice were head-fixed on a cylindrical treadmill in a custom natural virtual reality rig. A Neuropixels 1.0 or 2.0 probe (IMEC) was inserted orthogonally into right V1 at 1 µm/s using a motorized micromanipulator (Sensapex), and continuous broadband activity was acquired with SpikeGLX. After 30 min of dark adaptation, V1 placement was confirmed by audible multi-unit responses to a moving bar stimulus. The implanted pin, the probe ground, and the rig chassis were jumpered to a common ground. Channels lying outside V1 were identified before sorting from the depth profile of local field potential band power (delta, theta, beta and gamma) together with multi-unit activity along the shank, and the V1 span was selected interactively. Spike sorting used Kilosort4^39^ (nblocks = 5, duplicate_spikes_ms = 0.5) and was manually curated in Phy2 (https://github.com/cortex-lab/phy); only clusters labeled “good” were retained for analysis.

### Visual stimuli and display

Stimuli were presented with Stimpack (https://github.com/ClandininLab/stimpack), which warped each frame into a 180° × 360° spherical visual-field configuration rendered across two monitors positioned approximately perpendicular to the animal, with monitor position and orientation specified in the rig configuration. Stimuli were presented in open loop: the displayed images were independent of the animal’s running. Three stimulus classes were used: spatially dense uniform random noise (“white noise”), naturalistic movies and full-field Gaussian flicker. White-noise frames were generated from stored per-frame integer seeds: for each frame a pseudorandom number generator was seeded with the stored value, and pixel intensities were drawn independently from a uniform distribution over [0, 255] on a 36 × 72 grid, giving spatially and temporally uncorrelated grayscale noise. The grid was upsampled to display resolution by nearest-neighbor interpolation, preserving independence at the level of the noise pixels. Natural-scene footage was captured with a 360° camera (Insta360 ONE RS 1-Inch 360 Edition) mounted on a wheeled platform and rolled through an urban environment, yielding three clips recorded on separate days under differing weather and illumination and so differing in mean luminance, spatial statistics and scene dynamics. Movie frames were read from the source files and converted to grayscale (mean across color channels) before reconstruction. Each session comprised nine series: short, repeated blocks (10 epochs of ∼25 s; series 1–3 and 7–9) and long single-epoch blocks (∼25 min; series 4–6), interleaving white noise and each natural-movie clip before and after the long blocks. Placing repeated blocks at both the start and the end of the session allows recording stability to be assessed. Two silicon photodiodes (FDS1010, Thorlabs), one tracking stimulus luminance and one sampling a corner strobe rendered by the stimulus software, provided per-frame timing markers for post-hoc alignment of all data streams.

### Behavioral acquisition and eye tracking

Locomotion velocity and eye-tracking video were acquired concurrently with the neural data by custom acquisition software (https://github.com/jbmelander/jackfish). Gaze azimuth, gaze elevation, pupil position and blink events were extracted from the eye-tracking video by a single-camera, calibration-free gaze estimation method based on corneal reflections^20^. Briefly, infrared videography of the pupil and five corneal reflections from calibrated reference LEDs yields eye position in head-centered coordinates; the pipeline comprises geometric calibration of the head-rig, image processing for pupil and reflection localization, and gaze-trajectory reconstruction, with synthetic ground-truth validation indicating accuracy within one degree of visual angle. Eye-tracking data acquired at 30 Hz were interpolated onto a 50 Hz timebase to facilitate temporal alignment with other experimental measurements; this resampling does not increase the intrinsic temporal resolution of the original recordings or imply recovery of unmeasured eye movements.

### Data preprocessing and stimulus reconstruction

All signals were aligned to a common stimulus time base using photodiode-derived epoch anchors, with a start and stop anchor read from both photodiode traces for every epoch (63 epoch pairs per session). Stimuli were reconstructed at 50 Hz for all nine series, giving two variants per epoch: a static movie in screen-locked coordinates, and a shifted movie in retinotopic coordinates in which each frame was translated by the instantaneous gaze offset to compensate for eye movements. A 360 × 360 pixel crop centered on the population receptive field was selected per session by a spike-triggered-average tiling procedure. Firing rates were obtained by convolving spike trains with a Gaussian kernel (σ = 20 ms) and sampling at 50 Hz.

### Receptive field mapping

Linear receptive fields were computed using the standard method of spike-triggered averaging at a 50 Hz frame rate. Candidate ON and OFF subfield masks were detected automatically from the peak frame and then verified manually. Mask detection was performed on the raw spike-triggered average, while the amplitude metrics were computed after z-scoring the average, so that amplitude measures are independent of firing rate and comparable across units. With masks fixed, mask-restricted spatial subfields and ON/OFF temporal kernels were extracted and quantified for subfield area, compactness, spatial and temporal full-width-at-half-maximum, time-to-peak, signal- and contrast-to-noise, per-subfield centroid and peak position, and temporal-kernel amplitude and latency. Comparisons between screen-locked and gaze-corrected reconstructions were paired within unit. Each unit contributes a static and a shifted measurement from the same cluster, the same recording and the same curation procedure, with only the stimulus reconstruction differing, so that each unit serves as its own control. Units were included when they appeared in both the static and the shifted measurement sets.

### Saccade detection

Instantaneous eye speed was computed from the azimuth and elevation traces at 50 Hz by central difference, estimating velocity at each timepoint from the positions one sample before and after, with the first and last samples filled from their neighbors. Because azimuth and elevation are angular coordinates, azimuth velocity was scaled by the cosine of elevation before being combined with elevation velocity, giving angular speed in degrees per second. Samples at which gaze speed was undefined, for example during blinks, were set to zero. Saccades were detected as excursions of eye speed above a per-animal threshold set at the mean plus 1.5 s.d. of speed over all epochs of that animal concatenated, so that the threshold did not depend on the behavior within any one epoch (11–45° s⁻¹ across mice); onset and offset were the threshold crossings, with saccades lasting 40–420 ms (median 80–100 ms, 99% under 200 ms). For the saccade-locked sensitivity analyses (Fig. 3), onsets were defined by a fixed 30° s⁻¹ crossing, moved back to the point where speed first exceeded 25% of the peak, with a 200-ms refractory period. Amplitude was computed as the displacement between the first and last valid positions of the event, Δ = √(Δelevation² + (Δazimuth · cos ē)²), where ē is the mean elevation of the two endpoints. Peak velocity was the maximum speed within the event. Where a position sample was missing inside an event, the event was truncated at the first missing sample and discarded if fewer than two valid positions remained or if amplitude could not be computed.

### Encoding models (Figs 1 and 3B)

Encoding neural network models were convolutional networks predicting each unit’s firing rate from the preceding 640 ms and following 80 ms of stimulus at 72 × 72 pixels, grayscale, with successive time points entering as input channels. Stimulus intensities were normalized per session and periods during blinks set to zero. Batch normalization and softplus followed every convolution, with a final softplus on the output. All convolutions used valid padding. Training minimized a Poisson negative log-likelihood with Adam (learning rate 5 × 10⁻⁵, weight decay 5 × 10⁻³, cosine annealing to 10⁻⁶) for 50 epochs at batch size 256, on the two long blocks with the final 10 s of each held out for validation. Two variants were trained per animal, differing only in input: a static model receiving the screen-locked stimulus and a shifted model receiving the gaze-corrected reconstruction, with three seeds each. Units were screened with a higher-capacity model trained on all units (16 spatial channels; three layers of 64, 32 and 32 channels), retaining those whose held-out correlation exceeded 0.1 at any training epoch. Reported models were trained from scratch on this unit set and evaluated on the repeated series, which no model saw during training. Models were implemented in PyTorch 2.9 (CUDA 12.8) and trained on NVIDIA RTX 5090 and RTX PRO 6000 GPUs.

### Saccade and drift statistics (Fig. 1B)

The main sequence shows peak speed against amplitude for all detected saccades (n = 5,432, six mice) from the 50-Hz gaze trace; the human band is the saturating main sequence of ref. ^21^ (V = V_max_(1 − exp(−A/C)), V_max_ 600–800° s^−1^, C 15–20°). Drift was characterized by the mean squared displacement of gaze within fixations (≥0.3 s after a saccade; no blink or saccade within the lag) on native camera frames (30 Hz) for lags of 1–15 frames, fitted as MSD = 2σ^2^ + Kτ^α^ to separate tracking noise (σ) from drift; α near 1 indicates diffusion. The human drift line is MSD = 4Dτ with D = 20 arcmin^2^ s^−1^ (ref. ^22^; range 5–27 across individuals) and exponent 1.0 (ref. ^40^). Displacements were converted to photoreceptor spacings using a rod spacing of 0.05° in the mouse and a foveal cone spacing of 0.5 arcmin in the human.

### Model evaluation and noise ceiling (Fig. 1E–G)

Prediction accuracy was the Pearson correlation r between the model prediction and the single-trial response (20-ms bins) over the ten repeats of the held-out natural movie, per neuron (536 neurons, seven mice); explained variance was taken as r^2^. The change in explained variance with gaze correction was the ratio of summed r^2^ over the 309 neurons with r > 0.1 for either model, with a 95% confidence interval from 2,000 bootstrap resamples over neurons. The conventional noise ceiling (Fig. 1G) was expressed through the normalized correlation coefficient CC_norm_ (ref. ^41^), which divides r by the correlation attainable by a model that predicts the mean response across repeats; CC_norm_ = 1 marks the ceiling, and values above it arise because the retinal input, and hence the expected response, differs across repeats.

### Noise correlations (Fig. 1H)

On the repeated trials (two series of ten repeats, or one series in two mice), spike counts in 240-ms boxes were centered per series and box, removing the mean response, to give trial-to-trial deviations. The eye-movement contribution to each neuron’s deviations was the deviation predicted by the gaze-corrected model, scaled per neuron by its regression on the measured deviations; the residual was the data minus this term. Noise-correlation matrices (Fig. 1H, left) are correlations of deviations between neurons (48 neurons, one mouse). The share explained by eye movements was 1 − residual/data for the mean noise correlation, the summed covariance of neuron pairs and the mean single-neuron variance, computed per mouse (48, 33, 40 and 143 neurons in four mice) and averaged; the per-pair histogram (Fig. 1H, right) used pairs whose covariance exceeded the 95th percentile of a per-neuron trial-shuffle null (200 shuffles). As a control, each trial’s data were paired with the eye-movement term of a different trial.

### Locomotion–eye-movement model (Fig. 2)

The model (Fig. 2A) takes as input a locomotor command c(t), the running speed advanced by a fixed lead, passed through a static nonlinearity u = log(1 + e^b^(1 + c)^a^). Two kinetic pathways of the form of ref. ^23^ (a first-order kinetic block with active, inactive and resting states, followed by a threshold) follow. The saccade pathway converts u into a saccade probability per 20-ms bin through a logistic function of its active-state occupancy; the drift pathway converts u into log drift speed, to which a feedback kernel of time since the last saccade (ten log-spaced raised-cosine bases) and correlated noise fitted to the residual autocorrelation are added. Parameters were fitted to one mouse (series 4–6, 75 min) by maximizing the likelihood of the saccade train and by least squares on log drift speed, on even 150-s chunks of the recording and tested on odd chunks and vice versa; all curves in Fig. 2B–F are simulations on the held-out chunks (20 runs). Running onsets and offsets were defined as the 0.5-s smoothed speed crossing 2 cm s^−1^ with 5 s of stillness or running on either side (58 onsets, 50 offsets).

### Post-saccadic sensitivity (Fig. 3A–C)

Saccade-triggered rates (Fig. 3A, left) were averaged over isolated saccades (≥1 s after the previous saccade and ≥0.6 s before the next). LN models (Fig. 3A, right; Fig. 3B, left) were fitted to neurons with a white-noise receptive field (spike-triggered-average peak z ≥ 8 within 0– 280 ms; robust z against the map’s own pixels). The linear filter was fitted by ridge regression to one natural-movie series within a box at the receptive-field center (lags 0–0.4 s) and applied to the other series (both directions); the generator signal was standardized. The nonlinearity was the mean rate in quantile bins of the generator, computed before saccades (0.2–1 s before the next saccade, ≥1 s after the last) and in the post-saccadic peak window of the population response; sensitivity was the slope of a line fitted to rate against generator over the central 90% of the generator range. The slope ratio (peak/before) was compared with the rate ratio in neurons with a post-saccadic response (peak > 1.5 × baseline, baseline > 0.2 Hz; n = 46, five mice). For the CNN (Fig. 3B, right), sensitivity was the norm of the gradient of the predicted rate with respect to the input within the receptive-field box, averaged over the same windows, for the stimulus-only gaze-corrected CNN evaluated on the held-out repeated movies (all modeled neurons of five mice, n = 356). For the full-field comparison (Fig. 3C), a mouse viewing full-field luminance flicker was analyzed in the same way with the temporal spike-triggered average applied to the luminance trace as generator; rate and sensitivity ratios in the 40–200-ms post-saccadic window relative to fixation are medians across neurons with 95% bootstrap confidence intervals, for full field and for the natural movie (five mice).

### Eye-movement model of sensitivity (Fig. 3D–J)

The targets were LN sensitivities (slope as above, pooled over neurons of five mice and normalized to the slope during still fixation) in six families of conditions, each in the still and running states: post-saccadic sensitivity (40–200 ms) by saccade peak speed (5 bins, 20–400° s^−1^) and by preceding inter-saccade interval (3 bins, 0.3–60 s); the time course after isolated saccades (6 bins, 0.1–1 s); fixation windows by 0.5-s drift speed (6 bins, 0.25–16° s^−1^) and by time since the last saccade (6 bins, 0.5–60 s); and long fixations (≥3.3 s) by drift speed (5 bins), 62 bins in all, each with a 95% bootstrap confidence interval over neuron–movie pairs. In the model, gaze speed (saccades included) filtered with τ = 0.10 s drives two pathways: a threshold and power nonlinearity followed by a depleting pool, whose occupancy sets a gain, and a second depleting pool driven by the filtered speed directly, with its own rates and gain; sensitivity is the product of the two gains, normalized to still fixation. The eleven parameters were fitted by least squares to all 62 bins at once (family-equalized weights, three starts). The model has no locomotion input and no state-dependent parameters.

### Locomotion firing-rate ratio (Fig. 4A)

Running speed was derived from the wheel encoder and converted to cm s^−1^. For every recorded neuron with a stationary rate of at least 1 Hz (944 neurons, seven mice), the ratio of the mean rate in running bins (≥1 cm s^−1^) to that in stationary bins was computed over all series; the population value is the mean after trimming the 1st and 99th percentiles, and the spread across neurons is given as the interquartile range.

### Fast coupling of firing to eye movements and locomotion (Fig. 4B)

Saccade onsets (amplitude ≥3°; velocity threshold at the mean + 1.5 s.d. per animal), drift speed (eye speed with saccades and blinks interpolated out), running speed and the summed firing of the modeled neurons were band-pass filtered at 1–10 Hz (fourth-order zero-phase Butterworth, 50 Hz). Cross-correlations between firing at time t + τ and each covariate at time t were computed during running (>2 cm s^−1^ for ±1 s), using saccade-free bins for drift and locomotion; the same correlations were computed for the prediction of the gaze-corrected CNN of Fig. 1 on the same series. The null band is the mean over mice of the maximum absolute correlation obtained when the covariate was taken from a different series. Curves are means over five mice. The variance of saccade occurrence and of drift speed predicted by the locomotion model of Fig. 2 was computed on held-out halves of the data in 100-ms bins (1% and 19%) and after the 1–10 Hz band-pass (less than 1% for both).

### Joint encoding models (Fig. 4C)

For Fig. 4, a separate stimulus CNN was trained per mouse on the gaze-corrected or the screen-locked stimulus: input 72 × 72 pixels, 48 frames before and 4 after the predicted bin entering as channels; four convolutional layers of 14 channels (kernels 16, 14, 12 and 8 pixels, no padding), each followed by layer normalization, dropout (0.1) and softplus; a fully convolutional layer giving one map per neuron; and a learned per-neuron spatial readout with a final softplus. The eye-movement pathway was a 64-unit LSTM on gaze kinematics (speed, log speed, path length, saccade onset and amplitude, drift speed and path length, eye position) with per-neuron additive and log-gain readouts, plus a per-neuron kernel of time since the last saccade on 12 log-spaced basis functions (0–10 s). The locomotion pathway was a per-neuron linear filter of log running speed on ten causal log-spaced basis functions spanning 50 ms to 30 s. The pathways were summed with the scaled CNN output inside the softplus output nonlinearity.

### Training

The CNN was pre-trained on the stimulus alone on alternating 1-min blocks of the two long natural-movie series (Poisson likelihood, Adam, weight decay 10^−3^, L1 10^−6^ on the weights, 40 epochs), with the remaining blocks for validation. Each model was then fitted on the same series in two stages: with the CNN frozen, fitting the behavioral pathways and per-neuron scale and offset; then end to end, with all CNN weights fine-tuned jointly with the pathways (CNN learning rate 10^−4^, pathways 10^−3^, cosine schedule, early stopping on the final 30 s of each series). No penalty favored either behavioral pathway over the CNN or over each other; only the LSTM carried a weight decay (10^−4^). Models lacking a pathway were passed through the same schedule with that pathway fixed at zero. Two seeds were fitted per model and their predictions averaged. Held-out data were never used for training or model selection.

### Scoring and partition of locomotion-explained variance (Fig. 4D)

Models were evaluated on the repeated presentations of a natural movie absent from training (two series of ten repeats; one series in one mouse). Responses and predictions were binned at 240 ms and the per-series trial mean was subtracted, leaving trial-to-trial deviations; for each neuron the explained fraction R was the squared correlation between predicted and observed deviations. Because the screen-locked stimulus is identical on every repeat, the screen-locked CNN predicts none of this variance, so R of the screen-locked CNN with the locomotion pathway (W) is the variance attributable to running speed by a conventional analysis. Four models were fitted separately: W; the gaze-corrected CNN with the eye-movement pathway (IG); the full model (IGW); and the screen-locked CNN alone. For each neuron, the variance unique to running speed is R(IGW) − R(IG), and the part of the conventional credit that the gaze inputs explain equally well is R(W) minus this quantity (the commonality term, plotted in Fig. 4D). The pooled gaze fraction is the sum of this term over neurons divided by the sum of R(W) (431 neurons: 48, 33, 40, 143 and 167 in five mice). Confidence intervals are from a paired bootstrap over held-out trials (1,000 draws per mouse, the same draw for all neurons and models).

### Range over penalized refits

To establish how far the partition depended on how the joint fit divided credit between the pathways, the full model was refitted with a penalty on the mean squared output of either the eye-movement or the locomotion pathway at 12 log-spaced weights from 0.001 to 300, each with the full two-stage schedule and two seeds; for the gaze penalty the IG model was refitted under the same penalty. A refit was accepted if its held-out performance was not worse than that of the unpenalized model in each of four partitions of the repeat data (still and running periods, each split into a 2-s running mean and the residual), judged by the 95th percentile of the paired trial bootstrap of the difference or by the difference between the two unpenalized seeds; accepted levels were contiguous from the weakest penalty. The vertical line for each neuron in Fig. 4D spans the commonality term over the unpenalized fit and all accepted refits, and the reported range of the pooled fraction is its minimum and maximum over the same set.

### Behavioural states

Unless stated otherwise, running was defined as a 2-s mean wheel speed above 2 cm s^−1^ and stillness as below 0.5 cm s^−1^; Fig. 4A uses a 1 cm s^−1^ threshold on the instantaneous speed.

### Histological verification of electrode placement

To verify probe placement within primary visual cortex, the probe shank was coated with a fluorescent lipophilic carbocyanine dye (DiI or DiO; Thermo Fisher Scientific) immediately before insertion, by briefly dipping the shank into dye dissolved in ethanol and allowing it to dry, labeling the tissue along the full insertion track. Following the final recording session, animals were terminally anesthetized with isoflurane and transcardially perfused with 1× phosphate-buffered saline (PBS) followed by 4% paraformaldehyde (PFA) in PBS. Brains were extracted and post-fixed by immersion in 4% PFA overnight at 4 °C, then cryoprotected by sequential immersion in 15% and 30% sucrose in PBS at 4 °C until the tissue sank, indicating full equilibration. Coronal sections were cut at 70 µm on a cryostat, collected onto frosted glass slides, stained with DAPI mounting medium, and coverslipped. Fluorescence images of the probe track were acquired on an epifluorescence microscope using filter sets appropriate for the dye (DiI: ∼550 nm excitation, ∼570 nm long-pass emission; DiO: ∼484 nm excitation, ∼501 nm emission). Sections were additionally imaged under DAPI illumination to visualize cytoarchitectural landmarks. The fluorescent track was compared with coronal reference plates from the Allen Mouse Brain Atlas to confirm that the probe traversed the laminar extent of primary visual cortex and to assess the depth and tilt of the insertion relative to the V1 boundaries identified electrophysiologically during recording.

## Acknowledgements

We thank Thomas Clandinin for technical assistance and helpful discussions, Satchel Grant for assistance with computational modeling, and the members of the Baccus laboratory for support and helpful discussions. We thank Justin Carvalho, Dorey Clayton, Allan Borrayo, and the staff of the Stanford University Department of Neurobiology for logistical support, and Robert Schneeveis for design and technical contributions to virtual reality setups. We are grateful to Minseung Choi for experimental advice, technical assistance, and help with the development and generation of Stimpack stimuli. We acknowledge the support of Stanford Propel, Stanford Wu Tsai Neurosciences Institute, Stanford Bio-X, and Stanford Medicine Postbaccalaureate Experience in Research for providing funding, resources, and an interdisciplinary research environment. This work was supported by grants from the National Eye Institute (R01EY022933, R01EY025087, P30EY026877, and F32EY036275).

## Author contributions

S.A.B., J.B.M., Z.A. and D.D.A. conceived and designed the study. J.B.M., D.D.A., and J.C.W. performed the experiments and recordings. Z.A., S.A.B. and J.B.M. developed and fitted the computational models. D.D.A., Z.A., Y.F., and Q.X. performed computational analyses. Z.A., D.D.A., S.A.B. and J.B.M. wrote the paper with input from all authors. D.D.A., Y.F. and J.B.M. developed the eye-tracking software. S.A.B. supervised the project.

## Additional information

Correspondence and requests for materials should be addressed to Stephen A. Baccus.

