## Supplemental Figures for "Eye movements explain most of the locomotor modulation of mouse visual cortex"

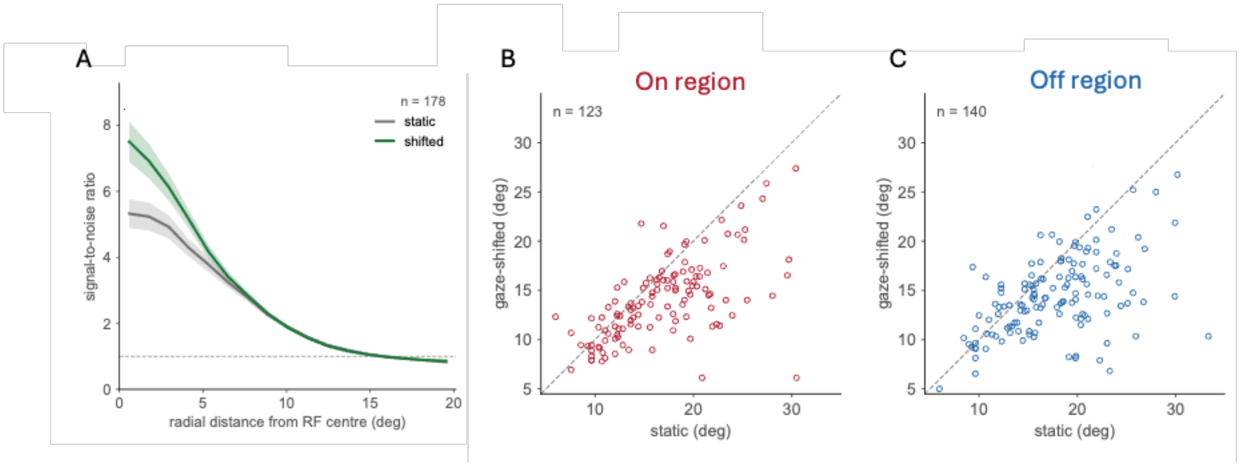


**Supplemental Figure 1. | Receptive field sharpening with gaze correction. A,** Signal-to-Noise Ratio (SNR) as a function of radial distance from the Receptive Field (RF) center in visual degrees for gaze-corrected (shifted, green) and uncorrected (static, grey) stimuli. SNR was computed as the mean response within an RF-centered mask divided by the standard deviation of responses outside the mask (background noise). **B,C,** The diameter of the On regions (**B**) and Off regions (**C**) of the RF for the gaze-shifted and static stimuli in visual degrees.

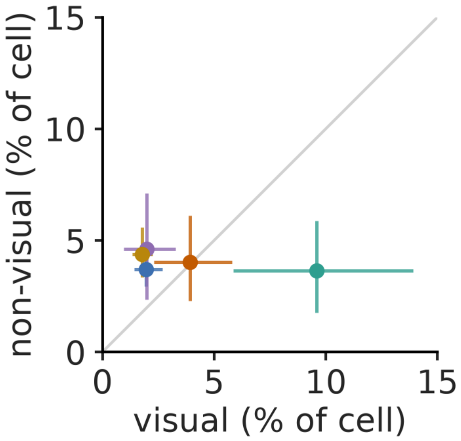


**Supplemental Figure 2.** | **Visual and non-visual components of the gaze contribution, per mouse.** For each neuron, held-out trial-to-trial variance explained was compared across three models: a CNN on the static movie, the same CNN on the gaze-shifted movie, and the gaze-shifted CNN plus an eye-position pathway. Visual is the gain from shifting the movie; non-visual is the further gain from the eye-position pathway. Points are means over neurons per mouse ($n = 5$), in percent of trial-to-trial variance; bars, 95% CI by bootstrap over neurons. Pooled over 431 neurons, the visual component is 42% of the gaze contribution (95% CI 36–47%). The non-visual component is consistent across mice; the visual component captured by the model varies and thus represents a floor that might be exceeded by a better visual model.
